# Calcium-dependent protein kinase 10 and longterm cytosolic calcium elevations shape cold-priming in *Arabidopsis thaliana*

**DOI:** 10.64898/2026.12.18.775062

**Authors:** Sieke Schaepe, Jan Oehlschläger, Anja Liese, Agnes Fekete, Britta Ehlert, Martin Müller, Marc R. Knight, Tina Romeis

## Abstract

Plants use cold acclimation during chilling conditions to prime themselves against freezing temperatures. This priming starts with the perception of decreased plasma membrane fluidity and the influx of calcium into the cytosol. Cold-responsive (*COR*) genes get activated and lead to altered cellular metabolism, resulting in the accumulation of cryoprotectants such as proline. Along with increased incorporation of unsaturated phospholipids in the plasma membrane, these changes render the plant more freezing tolerant. Previous studies identified calcium-dependent-protein kinases (CDPKs, CPKs in *Arabidopsis thaliana*) as vital positive regulators of cold acclimation, which act early during chilling-induced signaling. In this study, we established a priming protocol in which plants were exposed to three days chilling treatment and were then returned to ambient temperatures to screen for CPKs which are involved in late acclimation and memory. Here, we identified CPK10 which is expressed relatively late during cold acclimation. Loss-of-function of *CPK10* negatively impacts deacclimation responses, suggesting it is a negative regulator of cold acclimation. Knockout plants display enhanced freezing tolerance, proline accumulation, and accumulation of triacylglyerides with 52 acyl carbons during the memory phase after cold acclimation. Furthermore, we identified a unique calcium signature in primed plants, with enhanced resting cytosolic calcium concentrations present even three days after returning to ambient temperatures, highlighting the importance of calcium signaling both for acclimation and deacclimation. Understanding how plants “forget” their priming to low temperatures will prove indispensable for protecting plants against changing climate conditions in the future.

## Introduction

With roughly a third of the Earth’s landmass being free from ice perennially and around 40 % experiencing temperatures below −20 °C it becomes clear, that low temperatures pose a natural and seasonal limit on plant growth (Ramankutty et al., 2008). Plants from temperate climates (such as *Arabidopsis* thaliana) have developed a mechanism to protect themselves against freezing stress (temperatures below 0 °C) by exposure to chilling, non-freezing temperatures (15 °C to 0 °C) in a process called cold or freezing acclimation (Thomashow, 1999). Cold acclimation involves changes ranging from altered gene expression to metabolite composition (Chinnusamy et al., 2010). With climate change marching on, the conditions under which cold acclimation takes place are shifting. Milder and longer autumn periods delay the onset of chilling temperatures which shortens the time plants have to acclimate before the first frost (Liu et al., 2019; Rapacz et al., 2014; Vyse et al., 2019). In addition, warm spells during winter increasingly interrupt the acclimated state and trigger deacclimation, the loss of acquired freezing tolerance. Deacclimation can happen within days, much faster than acclimation itself, and plants may only partly regain their freezing tolerance afterwards (Kalberer et al., 2006; Zuther et al., 2015). This leaves plants exposed to sudden temperature drops in winter and spring, which may harm plant fitness and survival (Liu et al., 2019; Vyse et al., 2019). Understanding these processes are vital for directing efforts for more resilient crops in the face of climate change.

Cold acclimation is an example of “priming” of plants, by which abiotic or biotic stress exposure (priming stimulus) cause a molecular imprint (memory), leading to enhanced resistance upon a second stress exposure (triggering stimulus) before returning to a basal stress tolerance (deacclimation) after a given time after the initial priming stimulus has elapsed (Baier et al., 2019; Conrath et al., 2006; Hilker et al., 2016). The molecular mechanisms behind priming vary between different/priming stress combinations. For example, pathogen exposure of leaf tissue results in systemic acquired resistance (SAR) in distal tissue. N-hydroxy pipecolic acid (NHP), moving from in pathogen-exposed tissue and produced in distal leaf tissue, activates defense gene expression through both SA-dependent and independent signaling pathways (Vlot et al., 2021; Yildiz et al., 2021). Genetic priming can occur at the level of chromatin accessibility, through which epigenetic changes of gene expression temporally alter stress tolerance (Crisp et al., 2016; Friedrich et al., 2019; Lämke & Bäurle, 2017; Liu et al., 2015). Comparatively, priming can also occur on the individual protein level through post translational modifications, for instance, phosphorylation of sucrose transporter MdSUD2.2 by MdCIPK13 has been shown to enhance salt stress tolerance by increasing transporter activity (Ma et al., 2019). Kinases may also autophosphorylate to enhance their activity during priming, as described for calcium-dependent protein kinases (CPKs) in their role in regulating systemic immune signaling (Hake & Romeis, 2019).

Perception of lower temperatures occurs at the plasma membrane by sensing of the decreased membrane fluidity (Shi et al., 2018; Wei et al., 2026; Zhu, 2016). This in turn induces an increase in both cytosolic and nuclear calcium concentrations (Knight et al., 1996). Several calcium channels have been described in different plant species in recent years, which play a role in generating the cold-induced calcium signal, such as ANNEXIN1, COLD1, MCA1/2, and CNGC2/5/6/20 (Guo et al., 2025; Liu et al., 2021; Ma et al., 2015; Ming et al., 2025; Mori et al., 2018; Peng et al., 2024). CPK28 has been identified as one of the decoders of cold-induced calcium signals and was shown to initiate downstream transcriptional reprograming via transcription factor NLP7 (Ding et al., 2022). NLP7 activates cold responsive *COR* (cold-on regulated) genes such as *RD29A/LTI78*, regulated by transcription factors *CBF1/2/3*, which promote cold acclimation responses via the *ICE-CBF-COR* cascade (Chinnusamy et al., 2010; Hwarari et al., 2022; Kidokoro et al., 2022; Shi et al., 2018). Also CPK3 has been attributed to early cold signaling and being crucial for calcium signal oscillations via CNGC5/6 which are required for freezing survival (Ming et al., 2025). Another class of calcium-decoders, CIPK, was shown to regulate chilling stress responses, as reported for *OsCIPK7* in rice (Guo et al., 2023). Furthermore, calcium-regulated networks may overlap with ROS signaling, and ROS generating NADPH oxidases are implicated by genetic evidence to contribute to cold signaling (Di et al., 2025; Jiménez et al., 2026; Liu et al., 2022; Mittler et al., 2022).

Activated *COR* genes lead to metabolic reprograming to accumulate osmo-protectants like sugars and proline, which protect cells from freezing-associated dehydration (Feng et al., 2025; Govrin et al., 2019; Wei et al., 2026). External application of proline has a strong priming effect on plants and enhances freezing tolerance of crop plants (Raza et al., 2023; Szabados & Savouré, 2010). Cold acclimation further involves dramatic remodeling of cellular membranes, shifting to a higher ratio of unsaturated phospholipids to uphold membrane fluidity and integrity (Chong et al., 2025; Degenkolbe et al., 2012; Huang et al., 2025; Mazur et al., 2020). This is accompanied by the accumulation of unsaturated TAGs through degradation of toxic DAG precursors (Liu et al., 2025; Yang & Benning, 2018).

In this study we aimed to better understand the connection between priming and calcium-regulated networks, focusing on deacclimation and memory especially. In doing so, we identified and characterized a negative regulator of cold responses, CPK10. We show that *CPK10* is induced and functions late during cold acclimation and promotes deacclimation after cold priming. *cpk10* knockout enhances freezing tolerance in non-primed and primed plants and leads to increased accumulation of proline as well as unsaturated TAGs in primed plants. Furthermore, we identified a unique long-lasting cytosolic calcium elevation after cold priming, implicating calcium as a mediator of cold memory in plants.

## Results

### CPK10 expression is upregulated during late stages of cold acclimation

We set out to identify CPKs whose gene expression are induced at late time points of cold acclimation to freezing (in the following referred to as just “priming”) as potential candidate negative regulators. Cold acclimation to freezing involves a prolonged chilling treatment at low, but positive, temperatures, in this case 4 °C. To that end, a standardized growth protocol was established (Figure 1 A): Plants were grown for 42 days at 20 °C (Control; C) before being transferred to 4 °C for three days with samples taken after two hours of priming (2 h P) and three days of priming (day 3 P). Plants were then returned to 20 °C for three days with samples taken by at the end of the memory period (day 3 M). When this protocol was applied to *Col-0 Arabidopsis thaliana* plants and compared *CPK* gene expression changes to those of the known positive regulator *CPK28* (Ding et al., 2022), *CPK10* emerged as a late-induced gene during priming (Figure 1A). Compared to *CPK28*, which was induced as early as two hours after transfer to 4°C, *CPK10* was induced three days after transfer to 4 °C but not during the memory phase after transfer back to 20 °C (Figure 1 A).

**Figure 1:**
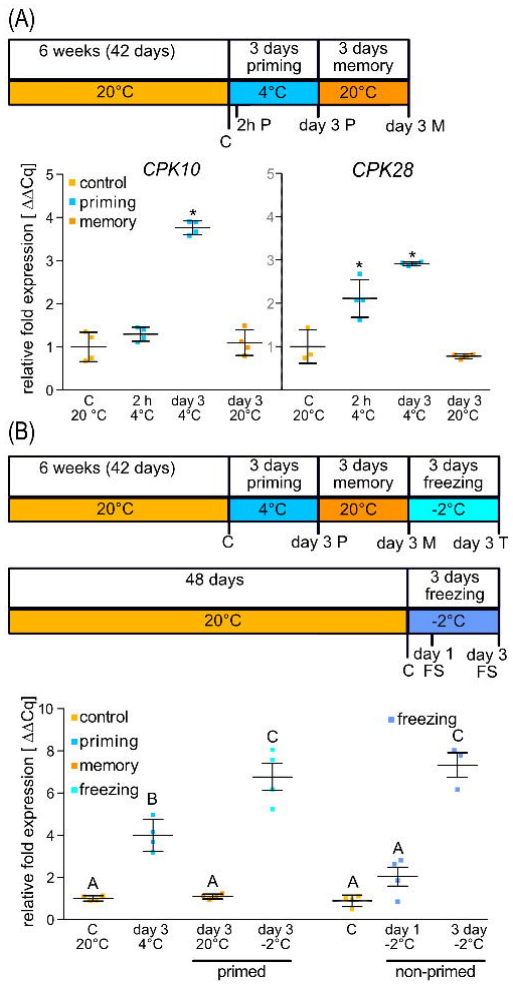
*CPK10* expression is upregulated late during priming **A)** Chilling (4°C) dependent gene regulation of *CPK10* (left) and *CPK28* (right). Plant samples were harvested after 6 weeks of growth at 20°C under short day conditions (control), after 2 hours or three days treatment at 4°C (priming), and after a subsequent memory phase of three days at 20°C (memory). **B)** Priming dependent regulation of *CPK10*. Plant samples were harvested after 6 weeks of growth at 20°C under short day conditions (control), after three days at 4°C (priming), after a subsequent memory phase of three days at 20°C (memory), and after a treatment at −2°C for three days (freezing). Non primed plants incubated for the same period at 20°C were directly exposed to −2 °C freezing stress (FS) for one or three days. Dots represent individual biological replicates, and different letters denote significant differences in expression between treatment groups (One-way ANOVA, Tukey´s post-test; p ≤ 0.05, n= 3-4). *CPK10* expression analyses were repeated three times with similar results. A) - B) Schemes of cold treatment for the priming experiments are shown above the charts.

Given its late induction, it was hypothesized that *CPK10* expression may be influenced by the severity of priming or by repeated priming with rising intensity. To test this, the growth protocol was modified to include a three-day freezing stress period. Plants were subjected to three days of priming at 4 °C, then subjected to a deacclimation phase for three days at 20 °C, were then transferred to −2 °C, and were sampled for *CPK10* gene expression analysis (day 3 T) (Figure 1 B). In parallel, plants that did not experience priming (non-primed) were grown at 20 °C for 48 days, were then subjected to three days of −2 °C freezing stress and were analyzed for *CPK10* gene expression after one and three days of freezing stress (day 1 FS, day 3 FS). *CPK10* expression was increased after freezing stress at −2 °C compared to 4 °C acclimation, but gene expression was unaltered between primed and non-primed plants. No significant increase of *CPK10* transcript levels was observed in non-primed plants after one day at −2°C. Taken together, our results identify *CPK10* to be a late-induced gene during priming. *CPK10* expression increased with the severity of the stimulus and was not influenced by previous exposure to chilling. Its late gene induction relative to *CPK28* raised the possibility that CPK10 may function as a negative regulator to dampens the priming response.

### Priming has a lasting effect on resting cytosolic Ca^2+^ levels

The gene expression screen identified a member of the calcium-regulated kinase network, CPK10, as a potential regulator of priming. We next asked whether changes in the cytosolic Ca^2+^ concentrations occur both during and after priming. Altered resting Ca^2+^ levels had previously been reported to be directly linked to resistance or tolerance to biotic and abiotic stress factors (Li et al., 2023; Li et al., 2025). *Col-0* plants expressing the ratiometric Ca^2+^ reporter R-GECO1-mTurquoise (R-GECO1-mT) were investigated using the established growth protocol, and cytosolic resting Ca^2+^ levels were visualized in leaf discs of plants after three days of priming and after either one- or three-days memory phase (Figure 2). In parallel, leaf discs were incubated for the same time at 20 °C as control for resting cytosolic Ca^2+^ levels upon incubation of leaf discs in water. The same protocol was applied to *cpk10-1* mutant plants expressing R-GECO1-mT. Neither wildtype nor *cpk10-1* plants expressing R-GECO1-mT showed altered resting cytosolic Ca^2+^ after three days of priming, but both genotypes showed elevated Ca^2+^ levels during the memory phase. While the effect of priming on resting cytosolic Ca^2+^ was weaker after three days of memory than after one day memory in both genotypes, the *cpk10-1* reporter line retained a significantly higher resting cytosolic Ca^2+^ level after three days of memory than the wildtype. These differences hint at a regulatory effect of CPK10 during the memory phase, continues beyond priming.

**Figure 2:**
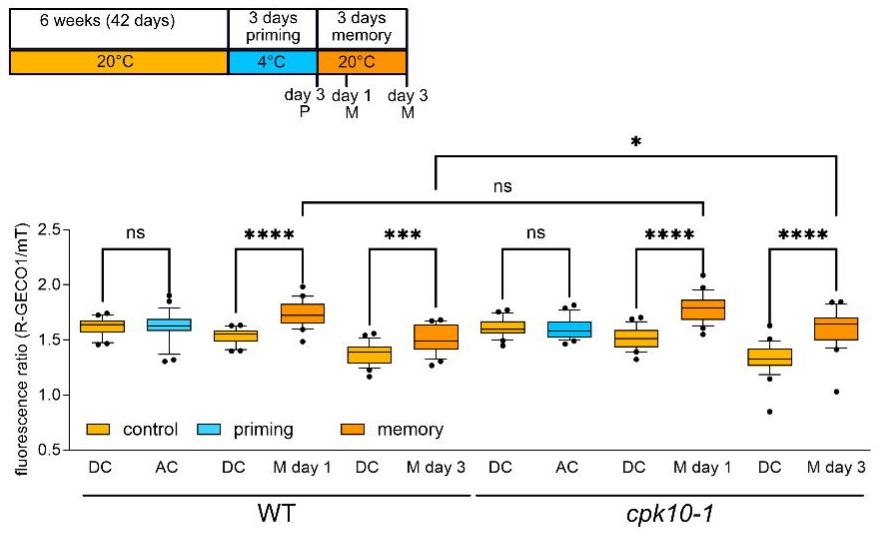
Priming involves changes in resting Ca^2+^ levels Cytosolic calcium concentration [Ca^2+^]_cyt_ was visualized in leaf discs of 6-week-old *Col-0* or *cpk10-1* plants using the R-GECO1-mTurquoise (R-GECO1-mT) Ca^2+^-reporter. Leaf discs of 6-week-old plants were exposed to chilling (4°C) for three days (AC) and transferred to 20 °C for one or three days (M). Because leaf disc preparation and four-to-seven days of incubation in water may influence cytosolic Ca^2+^-concentration, control leaf discs (DC) were incubated for the same time at 20°C. Box plots indicate the fluorescence ratio (R-GECO1/mT) of whole leaf discs in different conditions. Center lines, medians; squares, means with n = 24; box limits, 25th and 75th percentiles; whiskers extend to 10th and 90^th^ percentiles. Asterisks indicate significant differences between treated and DC samples (one-way ANOVA, Bonferroni´s posthoc-test with selected column comparison, p <0.05). Experiment was repeated a total of two times. Schemes of cold treatment for the priming experiments are shown above the graph.

### CPK10 is a negative regulator of priming and freezing tolerance

After establishing the expression pattern of *CPK10* and the altered resting cytosolic Ca^2+^ level after priming, the influence of the loss of function mutant *cpk10-1* on priming and freezing tolerance was assessed. To that end, both *Col-0* and *cpk10-1* plants were grown under the established protocol and subjected to three days of priming and subsequent memory. Afterwards, plants were subjected to a second priming period at 4 °C (repriming). Plants at the indicated time points (control, priming, day 1/3 memory, and day 3 repriming) were tested for their freezing tolerance using an electrolyte leakage assay (Figure 3). Freezing tolerance is expressed as the LT_50_, indicating the temperature at which 50 % ion leakage from leaves has occurred. Both genotypes showed a decreased LT_50_ after priming, during the memory phase, and after repriming, compared to the respective control. Direct comparison of wildtype with *cpk10-1* showed a significantly stronger reduction in the LT_50_ in *cpk10-1*, with the difference being most prominent during the memory phase. The enhanced freezing tolerance in the mutant line, identifies CPK10 as a negative regulator of acclimation (priming) responses with a particularly strong effect during the return from freezing to ambient temperature.

**Figure 3:**
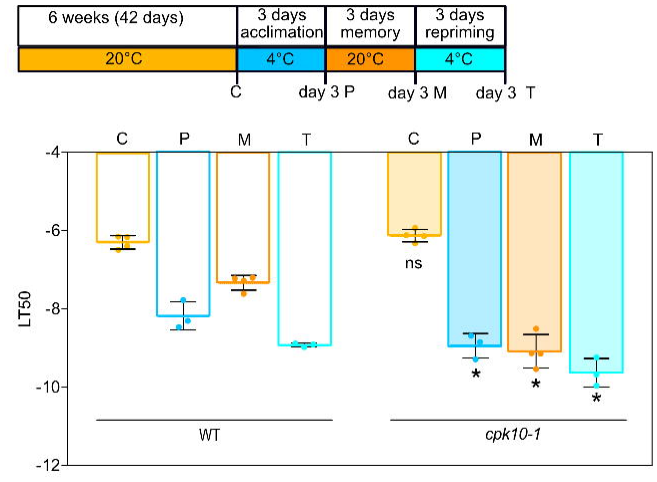
*cpk10* mutation results in enhanced freezing tolerance in electrolyte leakage assays Freezing tolerance of leaves from 6-week-old WT and *cpk10-1* plants (control) exposed to a priming stimulus of 4°C for three days (AC), a subsequent memory phase of three days (M), and an additional three days 4°C repriming stimulus (T). Freezing tolerance is expressed as the LT_50_, the temperature that resulted in 50% ion leakage from the leaves. Bars represent the means ± SD. Dots represent individual biological replicates (n = 3 - 4). Asterisks indicate significant differences between WT and *cpk10* for samples with the same treatment (one-way ANOVA, Bonferroni´s posthoc-test with selected column comparison, p < 0.05). Scheme of cold treatment is shown above the chart. The experiment was repeated three times with similar results.

### cpk10 mutation influences cold-induced metabolic reprogramming

Next, we asked whether the enhanced freezing tolerance of *cpk10-1* is correlated with changes in cryoprotective metabolites. The amino acid proline (Pro) is known to accumulate under acclimation conditions (Raza et al., 2023; Wei et al., 2026). The relative Pro abundance in *Col-0* and *cpk10-1* was compared before and after three days of priming, as well as after three days of the subsequent memory phase (Figure 4 A). While *cpk10-1* did not accumulate significantly more Pro during priming, the mutant displayed elevated Pro levels after three days of memory, consistent with the hypothesis of it having an extended influence beyond the priming phase (Figure 2). In contrast, Pro levels were reversed to baseline level after three days memory in the wildtype. Direct comparison of the relative Pro abundance after three days of memory revealed significant differences between *Col-0* and *cpk10-1* across three experiments (Figure 4 B).

**Figure 4:**
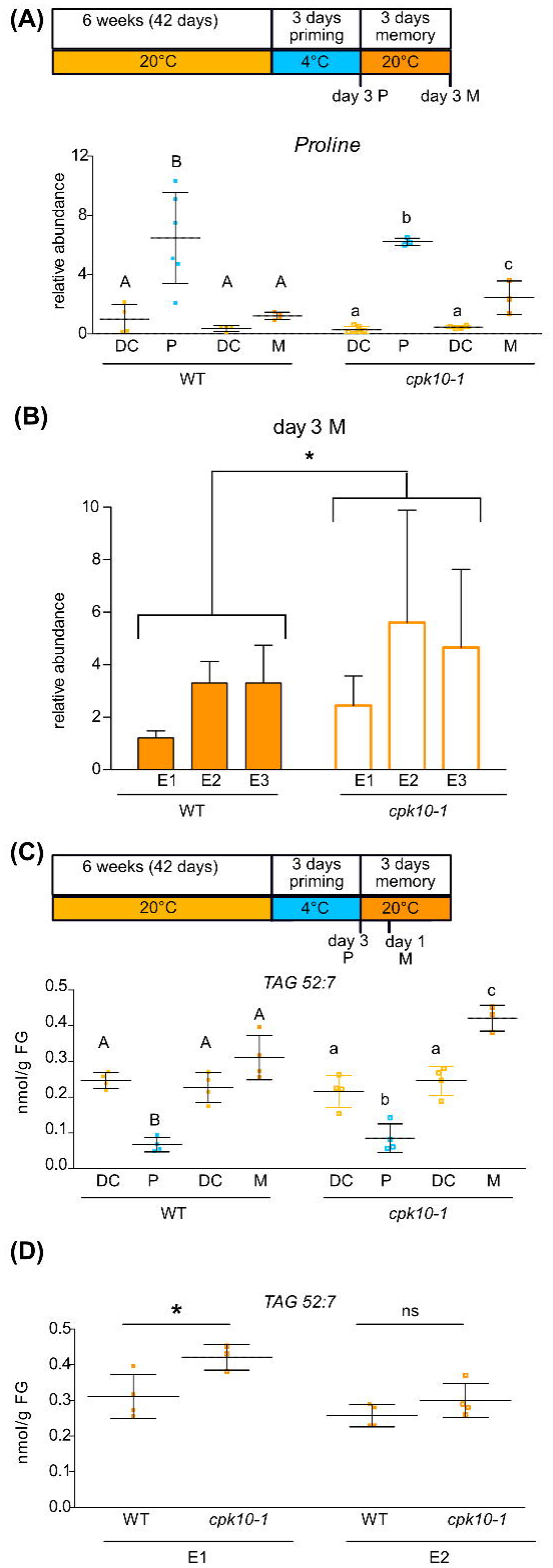
Cold induced changes in metabolites in WT and *cpk10* plants. A) 6 week-old plants were exposed to a priming stimulus of 4°C for 3 days (primed) and a 3 day memory phase (memory). Control naïve plants grown at 20°C were included (DC). Representative relative proline abundance during experimental priming setup. Proline content was normalized to the untreated WT. Different letters denote significant differences between treatment for every genotype (one-way ANOVA, Tukey´s posthoc-test p ≤ 0.05, n = 3 - 6). B) Proline content of WT and *cpk10-1* plants reveals significantly higher proline content in *cpk10**-1*** mutant for the time point three day memory. Bars represent mean ± SD from three independent experiments E1-E3. Paired t-test *= p ≤ 0.05 with n ≥ 3 for genotype per experiment. B also contains data included in A. C) Cold induced changes in the triacylglycerol with 52 acyl carbons and 7 acyl double bonds (TAG 52:7) in WT and *cpk10* plants. 6 weeks old plants were exposed to the priming stimulus of 4°C for 3 days (P) and samples were harvested after 1 day of memory phase (M). Developmental controls grown at 20°C were included (DC). Different letters denote significant differences between treatment for every genotype (one-way ANOVA, Tukey´s posthoc-test p ≤ 0.05, n = 3 - 4). D) TAG 52:7 content of WT and *cpk10* for the time point one day memory. Error bars denote mean TAG 52:7 content ± SD for 3 −4 biological replicates. T-test * = p ≤ 0.05 for genotype per experiment. D also contains data included in C. Schemes of cold treatment for the priming experiments are shown above the graph.

Following these results, we next looked at the effect of the *cpk10-1* mutation on other metabolic changes induced by acclimation. As freezing stress leads to the loss of membrane fluidity, cells alter their membrane composition to prevent further damage and ion leakage (Degenkolbe et al., 2012; Feng et al., 2025; Shomo et al., 2024). As part of this lipid remodeling, phospholipid degradation contributes to the accumulation of glycerolipids enriched in unsaturated fatty acids. Therefore, triacylglycerols (TAG) were analysed in *Col-0* and *cpk10-1* both during priming and during the following memory phase (Figure 4 C). Both genotypes show decreased TAG 52:7 levels during priming compared to control conditions and display an increase of lipid levels after one day memory, with *cpk10-1* accumulating more TAG 52:7 than wildtype. In addition, similar trends were also observed for TAG 52:4, TAG 52:5, and TAG 52:6 (Supplementary Figure 2). These data indicate that CPK10 has a modulatory effect also on lipid metabolism during priming.

### Cold-induced Ca^2+^ responses display biphasic behavior

We next asked whether CPK10 influences cold-induced cytosolic Ca^2+^ changes after previous priming. A previous study identified CPK3 as a regulator of chilling-induced Ca^2+^ influx via phosphorylation of CNGC5/6 (Ming et al., 2025). Interestingly, in *in vitro* kinase assays with affinity purified enzyme, CPK10 shows constitutive phosphorylation activity over a wide range of Ca^2+^ concentrations toward the synthetic substrate syntide-2. This is in line with previous results, which identified CPK10 as a substrate-dependent enzyme which displays only a weak calcium-dependency (Boudsocq et al., 2012). CPK10 carries as an unusual Thr in the EF3 motif (T454), which deviates from the consensus calcium-binding EF hand motif sequence of CDPKs. Yet, the amino acid substitution T454G substitution towards a consensus EF3 motif does restore a calcium dependency. In contrast, a mutation in the kinase active center results in a phosphorylation inactive enzyme (Supplementary Figure 1).

Cold-induced cytosolic Ca^2+^ changes were imaged in leaf discs from primed and non-primed *Col-0* or *cpk10-1* plants after cold-induction by the application of chilled water. A distinct biphasic Ca^2+^ response was observed, with a first sharp peak reaching its maximum around 15 s, and a second broader peak with the maximum around 4 min after chilled water application (Figure 5 A). Quantification of the area-under-the-curve (AUC) for the 1^st^ peak showed no effect of either priming or genotype. Quantification of the AUC of the 2^nd^ peak showed a tendency towards an increased Ca^2+^ signal in the primed *cpk10-1* samples compared to the non-primed *cpk10-1* samples (Figure 5 B). By comparison, the difference in the AUC of the later Ca^2+^ signal in *Col-0* was smaller in primed versus non-primed conditions. Overall, neither priming nor loss of CPK10 significantly altered cold-induced Ca^2+^ signals.

**Figure 5:**
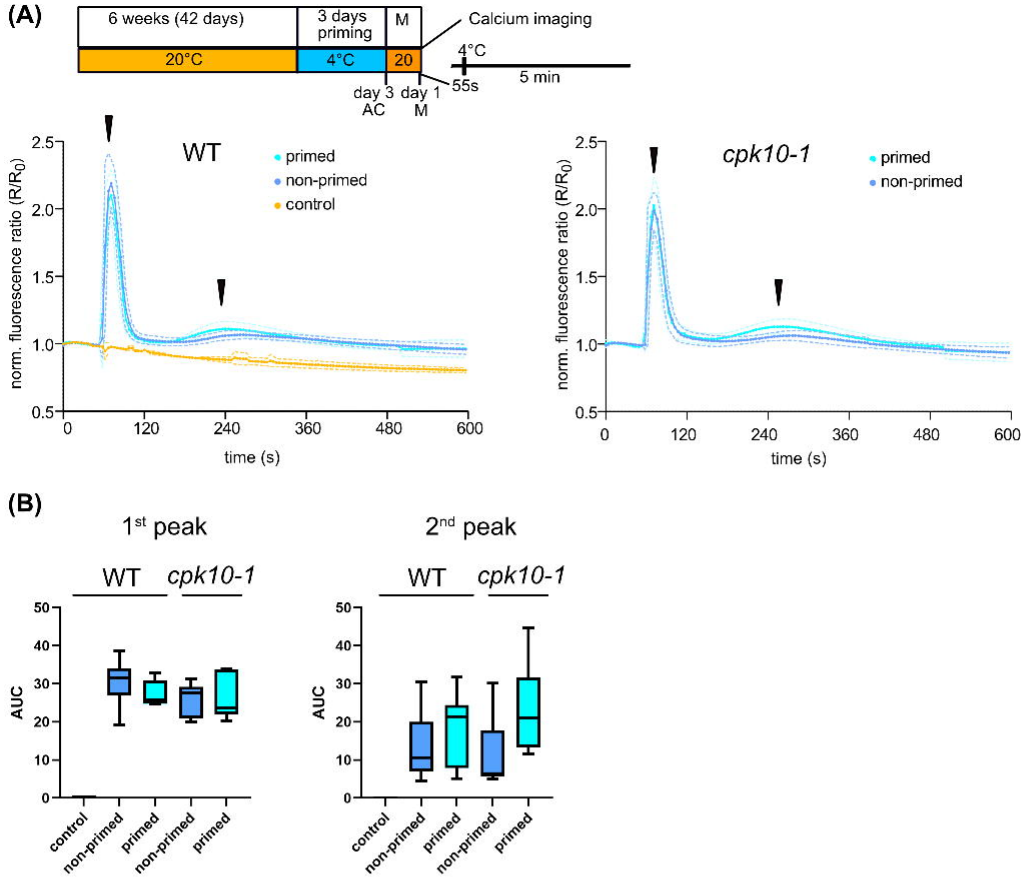
*cpk10-1* mutation has no significant effect on chilling-induced Ca^2+^ changes A) Cold induced Ca^2+^ changes in primed and non-primed leaf discs of six-week old *Col-0* or *cpk10-1* plants were analyzed using R-GECO1-mT fluorescence imaging. Shown is the intensity over time blot with the R-GECO1/mT fluorescence ratio normalized to the mean R-GECO1/mT fluorescence ratio of the time points before treatment (55 sec). The line connects the mean normalized fluorescence from 6 biological replicates for AC and non-AC and from 2 biological replicates for control (*Col-0* only). Dotted lines represent ± SD. Arrows indicate the two peaks used for the AUC analysis in B. B) Shown is the AUC for the 1^st^ peak (left) and for the 2^nd^ peak (right) for control, P, and non-P conditions for both *Col-0* and *cpk10-1*. Center lines, medians; squares, means; n = 2 for control or 6 for non-AC/AC; whiskers extend to 10^th^ and 90^th^ percentiles. Schemes of cold treatment for the priming experiments are shown above the graph.

## Discussion

In this study we identified CPK10 as a negative regulator of cold acclimation responses in *Arabidopsis thaliana*. Fascinatingly, CPK10 is expressed during late stages of acclimation but functions beyond that time frame and even during deacclimation. Accumulation of negative regulators of acclimation even under acclimation conditions has already been described for the regulators of *CBF* expression MYB15 and HOS1 (Agarwal et al., 2006; Ishitani et al., 1998). Unintuitively, plants accumulate these negative regulators to prevent extensive energy and resource expenditure (Medina et al., 2011).

CPK10 has previously been characterized with a function in nutrient nitrate signaling: together with CPK30/32 phosphorylating a nitrate sensor NLP7 (Liu et al., 2017). Remarkably, NLP7 has also been described as having a role in cold signaling in the context of CPK28 signaling. Phosphorylation of this transcription factor by CPK28 in the nucleus leads to activation of *COR* genes and thus promotes cold acclimation (Ding et al., 2022). Cold-induced cytosolic Ca^2+^ levels are critical for the CPK28 translocation from the plasma membrane to the nucleus to allow interaction with NLP7. In contrast to *CPK10*, *CPK28* expression is increased within 2 h after cold treatment and stays relatively high throughout the cold acclimation period. The *CPK10* gene is expressed comparatively late upon cold exposure, and CPK10 protein does not show a stringent Ca^2+^-dependency for cold-induced kinase activity. These data likely rather exclude a function for CPK10 during early cold signaling, and instead rather suggest a role in the dampening of later cold-related responses. These analyses allow neither the deduction of potential CPK10 phosphorylation substrates, nor the localization of the enzyme in the cytosol or nucleus during the onset of cold acclimation. Similarly to the translocation of CPK28 upon a chilling stimulus, it was also reported that CPK10/30/32 migrates to the nucleus upon nitrate perception (Liu et al., 2017). Transient overexpression of tagged CPK10 in *Arabidopsis* protoplasts which are exposed to chilling, revealed partial chilling-dependent translocation of CPK10 (Supplementary Figure S3). Translocation of CPK10 seems to be conserved across stress-responses and suggests that the main targets might be in the nucleus. Importantly, both the nucleus and the cytosol show distinct Ca^2+^ signatures during chilling signaling (Knight et al., 1996). However, whether CPK10 requires Ca^2+^ for its kinase function is unclear at this time. NLP7 was shown to be a target of CPK10 during nitrate signaling. Whether NLP7 is also a target of CPK10 during cold stress can only be hypothesized at this stage. It should be noted that the *in vivo* phosphorylation of NLP7 at residue S205 during nitrate signaling differs from the identified CPK28-recognized sites during cold stress (S793, S807, S808). It is therefore feasible to assume that the nitrate signaling-related phosphorylation observed in the N-terminal part of NLP7 activates the transcription factor in a different manner to the chilling-related phosphorylation at the C-terminal domain, likely mediating specificity of target gene activation in the nucleus. Such a specific phospho-code could explain how phosphorylation of NLP7 by CPK10 during late cold acclimation might deactivate the transcription factor and in turn inhibit *COR* gene expression. Selective mutations of NLP7 phosphorylation sites could in the future help to decipher the interplay of stimuli-specific phosphorylation states and the consequent effect on transcription factor activity. Possible phospho-status-dependent interactions with co-activators could serve as additional regulatory mechanisms to distinguish between nitrate and cold signaling function of NLP7. Notably, nitrate is partially required for the *NIA1/2/NOA1*-dependent production of nitric oxide NO. Chilling-induced NO accumulation promotes *CBF*-dependent gene expression and is required for full acclimation. Balancing nitrate levels to ensure both NO production as well as a functional primary metabolism is critical to ensure adaptation and survival during chilling conditions (Costa-Broseta et al., 2019; Xu et al., 2026; Zhao et al., 2009). All these observations suggest that CPKs act as key players in the discrimination and crosstalk between nitrate and chilling signaling.

Recent publications highlight how enhanced resting cytosolic Ca^2+^ levels influence abiotic and biotic stress responses, with high levels leading to autoimmunity as well susceptibility to cold and heat stress (Li et al., 2025). Cytosolic Ca^2+^ homeostasis is a highly controlled process, as Ca^2+^ is cytotoxic in mM concentrations (Carafoli & Krebs, 2016; Luan, 2026). Several pumps have been identified which transport Ca^2+^ out of the cytosol against a strong chemical gradient. Most prominent among them are Ca²⁺-ATPases of type IIA (ECA) and type IIB (ACA) (Li et al., 2023; Pittman & Hirschi, 2016; Sze et al., 2000). In this study, a unique long-lasting cytosolic Ca^2+^ elevation after cold acclimation was observed lasting into the memory phase, and which correlated with enhanced freezing tolerance. This is in contrast to a quadruple mutant line lacking *ACA4/8/10/11* in which enhanced cytosolic Ca^2+^ levels correlate to an increased susceptibility to both abiotic and biotic stress.

How a memory-related Ca^2+^ elevation is mechanistically decoded and translated into downstream responses is not clear at this time. Considering the timing of *CPK10* expression, CPK10 may target Ca^2+^ pumps during late cold acclimation and in the early memory phase to promote Ca^2+^ export from the cytosol, similarly to observed with CPK2/6/11 regulation of ECA1 (Liang et al., 2025). Over time, possibly involving targeted phosphatase activity, Ca^2+^ pumps may become inhibited, thus restoring and stabilizing cytosolic Ca^2+^ homeostasis. One may assume that CPK10 may similarly influence cytosolic Ca^2+^ efflux catalyzed by Ca^2+^pumps. In the absence of CPK10, consequently, with Ca^2+^ pumps no longer being activated, this may lead to prolonger elevated Ca^2+^ levels in the cytosol.

Cytosolic Ca^2+^ imaging recorded a biphasic Ca^2+^ response to early perception of a chilling/acclimation signal, being characterized by a first peak after 15 s, and a second peak after around 4 min. In response to early cold sensing, positive regulation of the Ca^2+^ channels CNGC5/6 by CPK3, and negative regulation by CaM2 has been reported (Ming et al., 2025). Furthermore, a multiphasic cold-induced Ca^2+^ oscillatory pattern in roots was observed, suggesting Ca^2+^ influx is orchestrated by an interplay between the CPK3-CaM2 calcium-binding and regulated modules with CNGC5/6. CPK10 may contribute in a similar manner to negatively regulate Ca^2+^ influx after cold sensing.

How acclimation *per se* impacts these responses is so far unknown. While the initial/ fast influx of Ca^2+^ after cold treatment is not altered in the *cpk10* mutant, the slower and more subtle second influx tends to be more pronounced in acclimated *cpk10* mutant plants. Our data hints at an effect of cold priming upon subsequent cold sensing and signaling, as well as a role for CPK10 in mediating these responses. Testing different *cpk* mutant lines, for example positive regulators of cold acclimation, in the context of priming could help to decipher how these different Ca^2+^ peaks affect subsequent downstream responses.

The function of CPK10 in promoting deacclimation after cold stress is supported by the observed enhanced accumulation of proline as well as of TAGs in the *cpk10* line during the memory phase. Proline is a well described cryo- and osmoprotectant and exogenous application has been shown to enhance cold tolerance in crop species (Govrin et al., 2019; Hong et al., 2000; Raza et al., 2023; Roychowdhury et al., 2025; Szabados & Savouré, 2010). Similarly, increased unsaturated TAG levels have been observed during cold acclimation as part of the detoxification after lipid remodeling (Degenkolbe et al., 2012; Liu et al., 2025; Mazur et al., 2020; Shomo et al., 2024; Yang & Benning, 2018). Fascinatingly, one of the key biosynthetic components of TAG biosynthesis, DGAT1, was found to be upregulated by NLP7 (Ding et al., 2022). Thus, the hypothesized downregulation of NLP7-mediated *COR* gene expression through CPK10 could explain the TAG accumulation in the *cpk10* line. The accumulation of both proline and unsaturated TAGs during the memory phase help to explain the enhanced freezing resistance of *cpk10*. If CPK10 regulates the expression of corresponding biosynthetic components or interacts with them directly will have to be determined in future work. Alternatively, CPK10 might also be involved in proline or TAG catabolism, thereby promoting degradation to achieve deacclimation.

Taken together, our work establishes CPK10 as a negative regulator of cold acclimation and a positive regulator of deacclimation (Figure 6). Freezing tolerance, both during acclimation and the memory phase is enhanced in *cpk10* mutants and acclimation-beneficial metabolites such as proline and TAGs with 52 acyl carbons accumulate in the mutant line. Direct targets of CPK10 have so far not been identified through this work, but we hypothesize that NLP7 may act as regulatory switch targeted by both positive and negative regulatory CPKs. Furthermore, we have uncovered a long lasting elevated resting Ca^2+^ in the cytosol after cold priming, which is dampened by CPK10. Future studies will help to uncover the underlying molecular mechanisms of CPK10 function both during late cold acclimation and memory. Understanding the molecular mechanisms during acclimation and deacclimation will prove valuable to enhance crop resilience in the face of the changing seasonal climates of the future.

**Figure 6:**
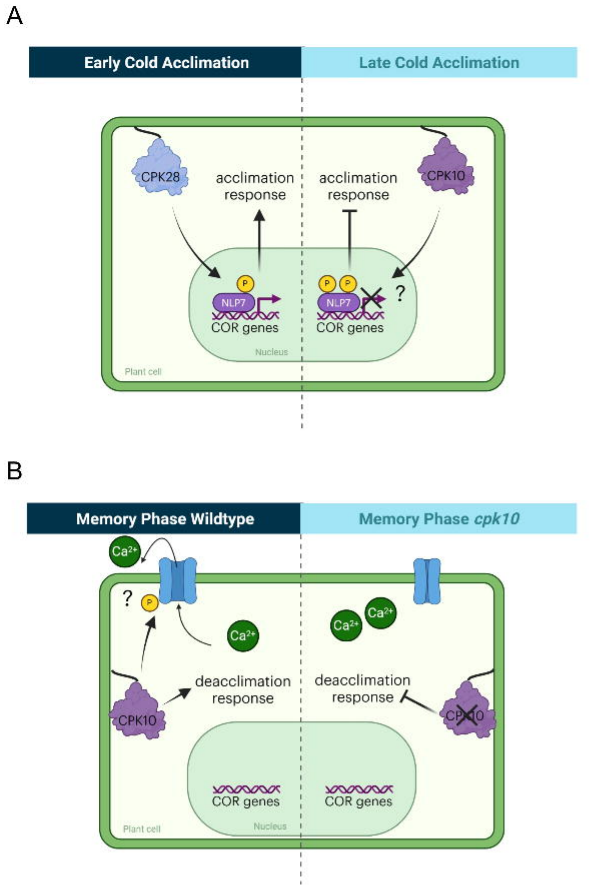
Proposed model of CPK10 regulation of cold acclimation A) During early cold acclimation, CPK28 relocates from the nucleus and phosphorylates NLP7 to activate *COR* gene expression. Downstream responses lead to cold acclimation via accumulation of cryoprotectants such as proline, lipid remodeling and the accumulation of unsaturated TAGs. During late cold acclimation, *CPK10* expression is induced and CPK10 also translocates into the nucleus. There it might phosphorylate NLP7 to repress *COR* gene expression and inhibit acclimation responses. B) During the memory phase after cold acclimation, wildtype shows elevated resting cytosolic Ca^2+^. At the same time, CPK10 promotes deacclimation, possibly by promoting export of Ca^2+^ from the cytosol. In the *cpk10* background, Ca^2+^ levels are increased together with proline and unsaturated TAGs, conferring enhanced cold and freezing resistance.

## Materials and Methods

### Plant Growth Conditions and Priming

The Arabidopsis plants were grown on standard potting mix soil (composition: organic soil material (raised bog peat, decomposition stage H2–H5), clay (raw clay), perlite fertilizers (Calcium carbonate, NPK fertilizer), vermiculite pH 5.8 (CaCl₂), salinity 1.5 g/L KCl) in a plant growth cabinet (CLF Plant Climatics) at a 8 h day /16 h night cycle with a photon flux density of 100 μmol m^−2^ s^−1^ during the day and a relative humidity of 60%. Day and night temperatures were set to 20°C and 18°C, respectively.

For priming, plants were grown at 20 °C for 42 days post germination and then transferred to a plant growth cabinet (Modell 36VL, CLF Plant Climatics) set to 4 °C constant temperature. After three days, plants were returned to 20 °C growth conditions. Depending on the experiment, plants were then transferred to −2 °C constant temperature for three days. Control plants were grown at 20 °C for the same time concurrent to priming.

### Plant lines

All experiments and analyses in this study were conducted using *Arabidopsis thaliana* plants of the Columbia-0 (Col-0) ecotype. The transfer DNA (T-DNA) insertion lines used were obtained from the Nottingham Arabidopsis Stock Center (NASC): c*pk10-1*… Salk_082441 (Alonso et al., 2003).

### RNA-Isolation and qRT-PCR for analysis of CPK gene expression

RNA from 50-200 mg homogenized leaf material of six-week old *Col-0* or *cpk10-1* plants was isolated using TRIsure™ RNA isolation kit (Bioline) according to the manufacturers protocol. cDNA synthesis was performed using the GoScript Reverse Transcription System (Promgea) from 2 µg isolated RNA according to the manufacturers protocol. cDNA was diluted to 50 ng/ µL and 1 µL used for qRT-PCR using the Thermocycler Bio-Rad CFX 96 (Bio-Rad). SYBR Green PCR Master Mix (Promega) was used together with primers for amplification of *ACTIN2* (fw: TCCCTCAGCACATTCCAGCAGAT, rev: AACGATTCCTGGACCTGCCTCATC) as a reference gene, *CPK10* (fw: CGACTTTTCCTCACCTGAACCCGC, rev: GACGCCGGAAGTGACGGTGG), and *CPK28* (fw:

CGATACCAAGGCCTCTACCA, rev: GCCGATGGTGTAGTGATCGT). Analysis was performed using the Bio-Rad CFX Manager 3.0 software (Biorad).

### Assessment of freezing tolerance via Electrolyte Leakage Assay

Freezing tolerance of *Col-0* and *cpk10-1* plants was tested via an Electrolyte Leakage Assay adapted from (Ristic & Ashworth, 1993). Three mature rosette leaves from three different plants per sample per genotype were cut and put upright into a glass vial with the petiole standing in 200 µL ddH_2_O. The glass vials were then transferred into a precooled (−1 °C) oil bath and incubated for 30 min. After incubation, a singular ice crystal was added to each vial. Following another incubation for 30 min, the oil bad was set to cool at a rate of 4 °C per hour. At defined time points, samples were removed from the oil bath equivalent to every 0.5-2 °C and put on ice overnight. The next day, vials were filled with 7 mL ddH_2_O and incubated for 16 hours at 4 °C on an orbital shaker at 100 rpm. For measuring the electrolytes, 1 mL of the sample solution was mixed with 2 mL ddH_2_O, and conductivity was measured using a conductometer (Mettler-Toledo). To determine the ratio of measured electrolytes in the solution to the total electrolyte content in the leaf, samples in the vials were boiled for 30 min at 100 °C and conductivity measured again. Electrolyte leakage is equivalent to the measured conductivity before and after boiling. The LT_50_ value was determined as the the log EC50 of the sigmoidal fit of the curve electrolyte leakage over temperature using the GraphPad Prism 11 software.

### Ca^2+^ imaging using R-GECO1-mT

*In planta* cytosolic Ca^2+^ changes were visualized using transgenic lines expressing the R-GECO1-mTurquoise fluorescence reporter. For analysis of resting cytosolic Ca^2+^ levels, leaf discs (d=5 mm) harvested from six-week-old plants of either *Col-0* or *cpk10-1* after three days cold-acclimation at 4 °C were incubated in 24 well plates in 1 mL ddH_2_O for one or three days at 20 °C and the fluorescence of R-GECO1 and mTurquoise was measured using the Zeiss Axio Zoom.V16 (Zeiss) fluorescence microscope. For detection of the mTurquoise fluorophore the built-in filterset 47 (λ_excitation_ 436/20 nm; λ_emission_ 480/40 nm) was used with an illumination time of 300 ms. For detection of the R-GECO1 fluorophore the built-in filterset 43 HE (λ_excitation_ 550/25 nm; λ_emission_ 605/70 nm) was used with an illumination time of 750 ms. Using the Fiji imageJ software, the images were analyzed as follows: a gaussian blur of 1 was applied; the image converted into 32 it; the threshold adjusted to remove background signals; the signal image of R-GECO1 was divided by the signal image of mTurquoise; the mean grey value of the R-GECO1/mTurquoise signal image was measured. Visualization and statistical analysis of the data were performed using GraphPad Prism 11 software.

For analysis of cold-induced cytosolic Ca^2+^ changes, leaf discs (d=5 mm) harvested from six-week-old plants of either *Col-0* or *cpk10-1* after three days of cold-acclimation at 4 °C or control incubation at 20°C were transferred into 24 well plates incubated in 1 mL ddH_2_O overnight. The next morning, 900 µL water was removed from each well and R-GECO1-mTurquoise fluorescence was measured for 1 min. For treatment either 900 µL room-temperature or 4 °C-cold ddH_2_O was added to the leaf discs and fluorescence signals were measured for a total of 600 seconds with images taken roughly every 4.4 seconds. Images were analyzed as described above. Mean grey values were normalized to the average signal of the timepoints before treatment in Microsoft excel. Visualization and statistical analysis of the data was performed using GraphPad Prism 11 software. For determining the area-under-the-curve for the 1^st^ peak, time points until 120 seconds were used while for the 2^nd^ peak, time points from 120 seconds until 600 seconds were used.

### Extraction polar metabolites and GC-MS measurement

55-60 mg of homogenized leaf material from six-week old *Col-0* or *cpk10-1* plants was resuspended in methanol containing 17 µg/ml ribitol as an internal quantitative standard. After resuspension, samples were incubated at 70 °C for 15 min and shaking at 1100 rpm. 200 µL chloroform was added, and samples were mixed by vortexing and incubated at 37 °C for 5 min and shaking at 1100 rpm. After addition of 400 µL ddH_2_O, cell debris was pelleted by centrifugation at 20800 x g for 5 min. 160 µL of the upper phase, containing polar metabolites, was transferred and dried at 30 °C through vacuum evaporation. For methoxyamination, 40 µL 20 mg/ mL methoxyaminehydrochloride in pyridine was added to the dried pellet and incubated at 30 °C for 1.5 h and shaking at 800 rpm. For later assignments of retention times, 10 µL of an alkane mixture in pyridine was added, containing 0.22 mg/ mL of n-decan, n-dodecane, n-pentadecane, n-octadecane, n-nonadecane, n-docosane, n-octacosane, n-dotriacontane, n-hexatriacontane respectively. For trimethylsilylation of metabolites and as a solvent for GC-MS, 70 µL of N-methyl-N(trimethylsilyl)trifluoroacetamide MSTFA (Machery Nagel) was added and the samples mixed at 37 °C for 30 min.

Per autosampler, 1 µL of the MSTFA solution containing the derivatized polar metabolites were injected into the PTV injector of the TRACE GC Ultra-DSQII GC-MS (Thermo Fisher Scientific). Injection was performed at a constant temperature of 200 °C. Analytes were separated on a 30 m x 0. 25 mm capillary column with 0.25 µm thickness (Varian FactorFour Column VF-5ms, Agilent Technologies). The following GC-MS program was used: after injection, 70 °C for 1 min; 70-350 °C with a heating rate of 9 °C/ min; 6 min at 350 °C. Helium was used as the carrier gas with a flow rate of 1 mL/ min. After electron impact ionization, positive analyte ions were detected in the Single-Quadrupol-MS with a full scan mode of a mass range of 40-800 u. Xcalibur® software (Thermo Fisher Scientific) was used for analysis. Identification and relative quantification of analytes was performed using Tag-Finder (Luedemann et al., 2008) after spectral baseline correction using MetAlign software (University Wageningen). Measured metabolite abundance per sample was normalized to the abundance of 1,2,3,4,5-pentakis-O-trimethylsilyl-ribitol and the fresh weight of leaf material. Visualization and statistical analysis were performed using GraphPad Prism 11 software.

### Lipid analysis of acclimated plant material

Lipid analysis was performed according to the method described by (Mueller et al., 2015). Snap-frozen plant material from acclimated and non-acclimated *Col-*0 and *cpk10-1* plants was extracted using a modified Bligh-Dyer method, and the organic phase was analysed using an Acquity Ultra Performance Chromatography system coupled to a Synapt G2 HDMS quadrupole time-of-flight hybrid mass spectrometer (Waters). The lipids were separated on a BEH C18 column (2.1 × 100 mm × 1.7 µm, Waters) using a binary solvent gradient. The identified TAG species were analysed using the peak areas of the extracted ion chromatogram at mass-to-charge ratios of the ammonium adduct and the internal standard technique (response factor of one).

### Expression construct cloning, protein expression and purification

Expression constructs of CPK10, CPK10 T454G (ΔEF3), and CPK10 D187A (kinase deficient) were generated by cloning of the CDS into the pet30a vector backbone via restriction cloning. Primers used in this study are shown in Table S1.

Proteins were expressed in *E. coli* BL21 cells. Inoculated bacterial cultures were grown in LB media at 37 °C and shaking at 120 rpm until an OD_600_ of 0.6-0.8. Protein expression was induced with IPTG at a final concentration of 0.5 mM and cells were harvested by centrifugation after incubation for 4 h at 18°C and shaking at 120 rpm.

Purification was performed using an affinity chromatography approach with Ni Sepharose 6 Fast Flow (GE-Healthcare) according to the manufacturers protocol. Kinase activity was assessed using the artificial substrate peptide syntide-2 (Hashimoto & Soderling, 1987) and labeled γ^32^P-ATP. Purified protein was mixed with 10 µL 1 mM syntide-2 peptide, 5 µL reaction buffer (5 mM ATP; 10 mM MgCl2; 6 μCi ^32^P-ATP), and 10 µL Ca^2+^-EGTA-buffer at ranging final Ca^2+^ concentrations. Final Ca^2+^ concentrations were calculated using CaMgATPEGTA-NIST.htm based on (Patton et al., 2004). Kinase reaction was incubated for 20 min at room temperature and stopped by addition of 10 % v/v phosphoric acid. Reaction mixture was pipetted onto P81 paper discs (d=4 mm), dried, and washed thrice with 1 % v/v phosphoric acid. P81 paper discs were transferred into a 96 well plate, covered with 200 µL scintillation liquid, incubated for 30 min and counts per minute measured using the Plate CHAMELEON™V liquid scintillation microplate reader.

### Isolation and Transformation of Arabidopsis thaliana protoplasts

Mesophyll protoplasts were isolated from leaves of 4-5 week old *Col-0* plants, using a protocol adapted from (Yoo et al., 2007). Protoplasts were co-transformed with *p35S::CPK10-YFP* and *pENTR*::*bZIP5-RFP (Wirthmueller et al., 2015)* expression was analyzed by confocal microscopy using the cLSM510 (Zeiss). The following excitation and emission wavelengths were used: λ_excitation_ (YFP) 514 nm; λ_emission_ 524-530 nm, λ_excitation_ (RFP) 561 nm; λ_emission_ 585-595 nm. Before confocal imaging, protoplasts were incubated either at 20 °C or at 4 °C to compare the effect of cold stress on CPK10-YFP localization. Using the Fiji imageJ software, the images were analyzed as follows: a gaussian blur of 1 was applied; z-stacks were compiled into a single projection; the image converted into 32 it; the threshold adjusted to remove background signals; nuclear RFP signal was set as ROI; ROI was transferred to YFP signal image; mean grey signal value of ROI for nucleus and for whole protoplasts were measured. Mean grey values were transferred to excel and nuclear YFP fluorescence signal was normalized to whole protoplast YFP fluorescence signal. Visualization and statistical analysis of the data was performed using GraphPad Prism 11 software.

Protein expression was validated by protein extraction from protoplasts and Western Blot immunodetection using specific antibodies.

## Acknowledgements

We thank Sylvia Krüger, Carsten Proksch at the Leibniz Institute of Plant Biochemistry, and Ruth Lintermann and Renate Grübnau at Freie Universität Berlin, for excellent technical support, sample acquisition and plant care. We also thank Timo Flügel and Carlotta Marie Wehrkamp for their contributions to the project during their bachelor theses. TAG analysis was conducted by assistance of Maria Lesch at the Metabolomics Core Unit, University of Würzburg.

## Author Contributions

S. Schaepe, A. Liese, und A. Fekete performed the experiments. A. Liese and J. Oehlschläger designed figures and figure legends. J. Oehlschläger and M. Knight wrote the manuscript. T. Romeis, A. Liese, S. Schaepe, A. Fekete, and M. Müller proof-read the manuscript T.Romeis and B. Ehlert conceptualized the project.

## Data Availability

The data underlying this article will be shared on reasonable request to the corresponding author.

