## Supplemental for "Calcium-dependent protein kinase 10 and longterm cytosolic calcium elevations shape cold-priming in *Arabidopsis thaliana*"

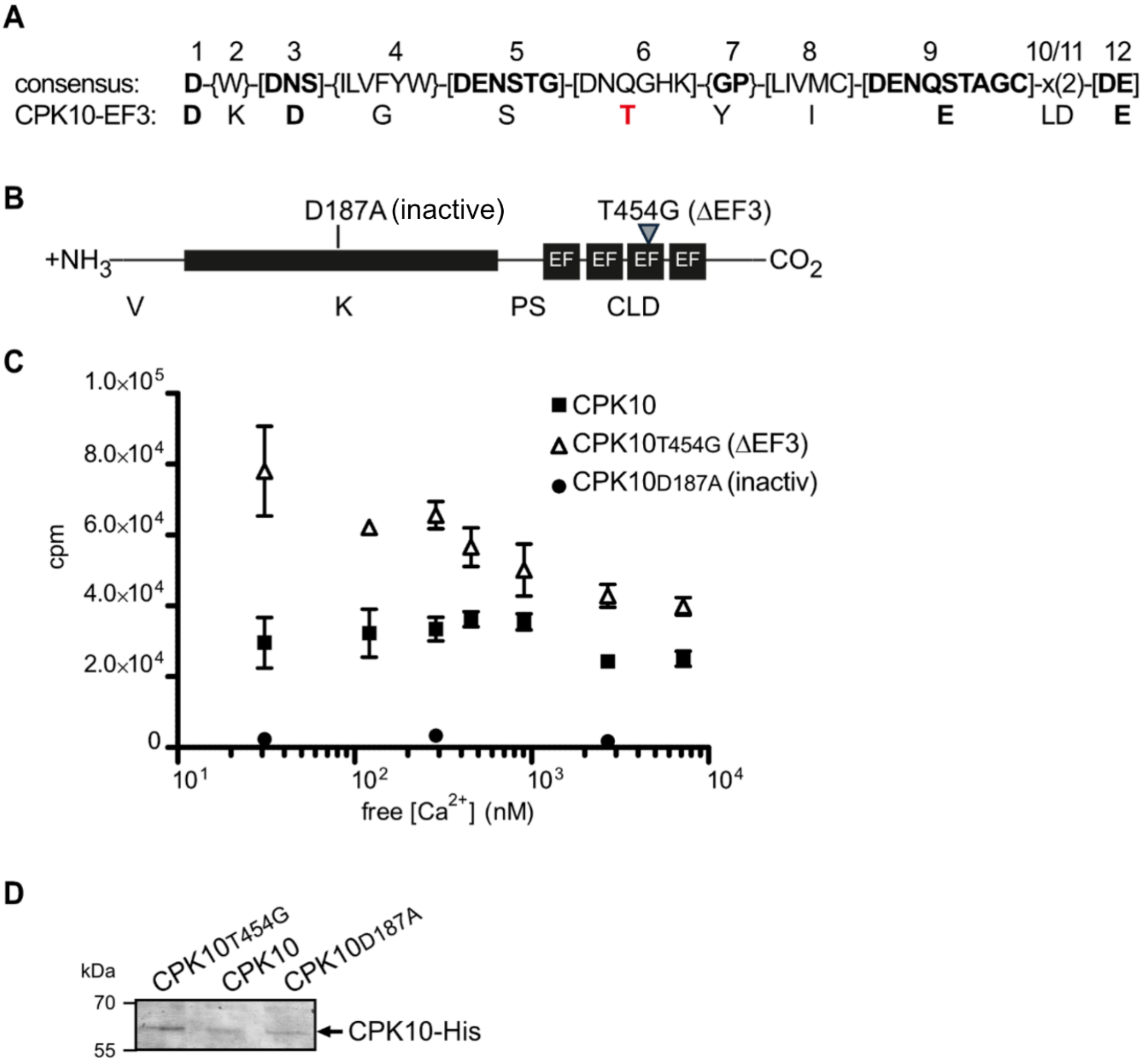



Figure S1: CPK10 kinase activity does not depend on $Ca^{2+}$ binding

Kinase activity of CPK10, CPK10 T454G (ΔEF3), and CPK10 D187A (kinase inactive) on syntide-2 in presence of increasing $Ca^{2+}$-concentrations. Kinase activity is indicated in counts per minute (cpm). Triple and double estimates of phosphorylated syntide-2 evaluated by scintillation counting are shown (means ± SEM). The experiments were independently repeated three times with similar results.

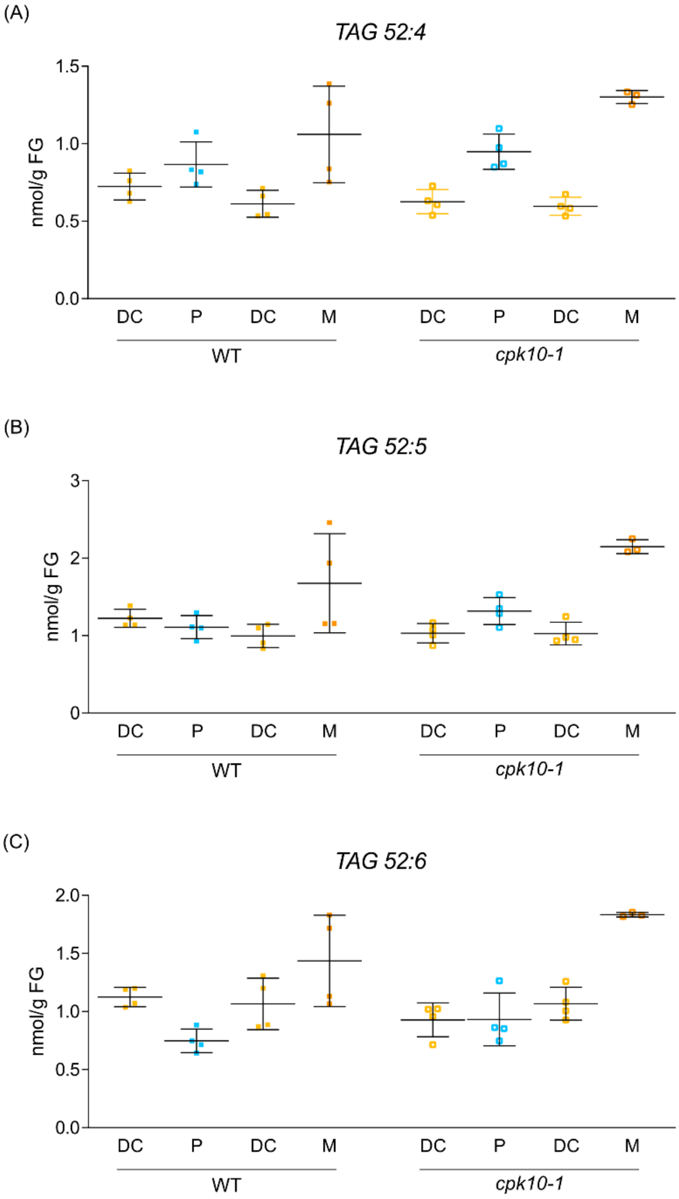


### Figure S2: *cpk10-1* shows increased TAG accumulation during memory phase

Cold induced changes in the Triacylglycerol 52:4 (A), 52:5 (B), and 52:6 (C) in WT and *cpk10-1* plants. 6 weeks old plants were exposed to the priming stimulus of 4°C for 3 days (P) and samples were harvested after 1 day of memory phase (M1). Developmental controls grown at 20°C were included (DC). Priming assay was performed as described for Figure 4. Shown data is representative of two independent experiments.

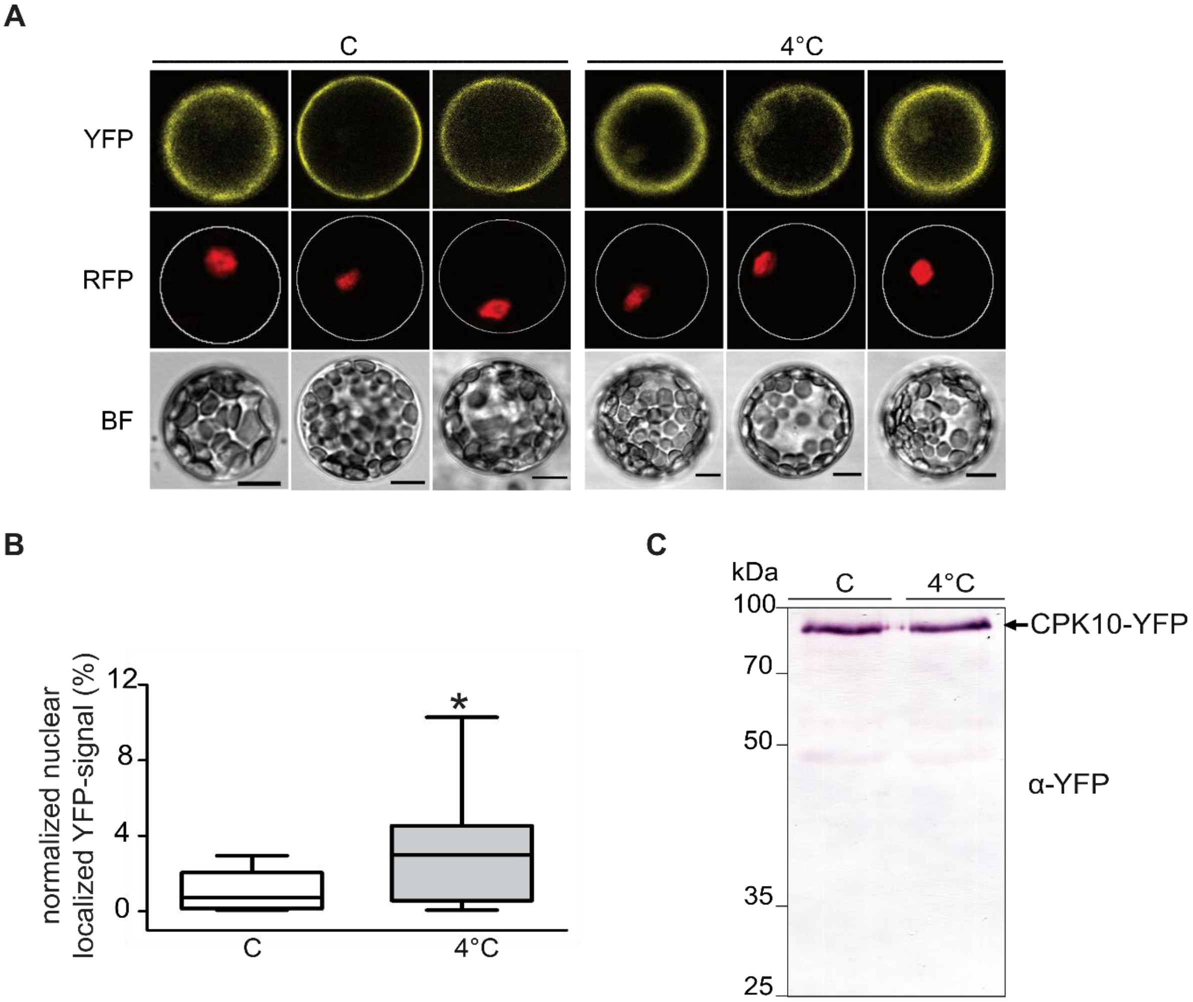


Figure S3: CPK10-YFP relocates from the plasma membrane to the nucleus upon cold treatment in protoplasts

(A) For the same protoplast, YFP-, nuclear localized basic leucine zipper 5 (bZIP5)-RFP-fluorescence and bright field (BF) images are shown. The images are representative of 10 room temperature and 27 4°C incubated protoplasts. Scale bar, 10 µm. (B) Box plots indicate nuclear localized YFP-fluorescence intensity normalized to whole protoplast YFP-fluorescence intensity. Centre lines, medians; center boxes, means with $n = 10$-$27$; box limits, 25th and 75th percentiles; whiskers extend to ± min to max. Asterisks indicate significant differences between treatments (T-test $* < 0.05$) (C) Expression control of CPK10-YFP proteins were visualized with anti-GFP antibody.

Table S1: Cloning primers

| Primer | Sequence |
| --- | --- |
| Forward Primer CPK10 CDS in pet30a | ATGGTACCATGGGTAACTGTAACGCCTG |
| Reverse Primer CPK10 CDS in pet30a | ATGAGCTCTTAAACAGGAACAGTTTGTC |
| Forward Primer CPK10 CDS in pXCS | GCCTCGAGATGGGTAACT |
| Reverse Primer CPK10 CDS in pXCS | TACCCGGGAACAGGAACA |
| Forward Primer CPK10 T454G EF3 Mutagenesis | TTTCGACAAAGATGGAAGTGGATACATTGAAC |
| Reverse Primer CPK10 T454G EF3 Mutagenesis | GTTCAATGTATCCACTTCCATCTTTGTCGAAA |
| Forward Primer CPK10 D187A Mutagenesis | AATGGAGTTATGCATCGAGCTTTGAAACCTGAGAATTTC |
| Reverse Primer CPK10 D187A Mutagenesis | GAAATTCTCAGGTTTCAAAGCTCGATGCATAACTCCATT |
